# The Separable Organization of Molecular Variation in the Brain

**DOI:** 10.64898/2026.12.17.774981

**Authors:** H. Jabran Zahid

## Abstract

Organismal function requires coordination among cell types, yet the underlying organizational principles remain poorly understood. Here we analyze brain transcriptional and chromatin accessibility data from 352 healthy donors and a multiregion cohort of 84 donors spanning Alzheimer’s disease (AD) pathology. Across six major cell types and both modalities, molecular variation in any profile can be predicted from any other profile of the same donor through linear transformations common to all donors. This motivates a separable representation comprising a single molecular state capturing information shared across an individual’s profiles and cell-type- and modality-specific linear mappings relating this state to each observed molecular profile. The resulting model captures 72% of total reproducible molecular variance. A single set of mappings applies across donors, cohorts, ages, sexes, levels of AD pathology and brain regions, with substantial molecular differences across these conditions captured by variation in donor-specific molecular state. The mappings are closely linked to cell-type identity, while the molecular state characterizes the individual across anatomically distinct brain regions and accounts for the diverse molecular manifestations of aging and AD. These findings reframe cell-type-specific molecular variation as distinct manifestations of an individual’s molecular state within a largely invariant multicellular organization.

## Introduction

Biological state is integrated at the level of the organism, requiring coordination across cells, tissues and organs [1]. Understanding this integration requires not only characterizing the constituent parts of a biological system but also the relationships that organize them. At the molecular level, single-cell technologies have enabled increasingly detailed descriptions of individual cell types and their variation across individuals. However, how molecular variation across cell types within individuals is organized and the stability of this organization across biological conditions remain poorly understood. Aging and disease provide important settings in which to investigate this organization, as both are associated with molecular changes in diverse cell types.

Recent advances in single-cell technologies have enabled the study of multicellular systems and their organization along several complementary dimensions. Large-scale single-cell atlases have characterized the molecular identities of various cell types [2, 3], while spatial transcriptomics has revealed their organization into anatomical niches and cellular communities [4, 5]. Studies of intercellular communication have further characterized the signaling interactions that connect different cellular populations [6]. Although coordinated patterns of transcriptional variation across cell types and individuals have also been documented [7], the organizational principles underlying this coordination remain poorly understood.

Our previous work in peripheral immune cells established a separable organization of transcriptional variation across cell types [8]. Within an individual, molecular variation in any cell type can be predicted from that in any other through donor-independent pairwise linear transformations. These observations suggest that substantial molecular information is shared across cell types and that this information can be separated from the linear relationships linking any two cell types. We formalized this idea through a representation in which a single, shared donor-level molecular state is related to the observed molecular profiles of distinct cell types through cell-type-specific linear mappings. Importantly, these mappings remain largely invariant across *in vitro* perturbations and *in vivo* longitudinal changes, with the corresponding transcriptional changes captured by variation in the donor-specific molecular state. Based on these findings, we hypothesize that the separability observed in immune transcriptional responses may reflect a more general organizing principle of multicellular biology.

The brain contains highly specialized cell types distributed across anatomically distinct regions[9], making it an especially informative system in which to test this separability hypothesis. Single-cell studies have revealed extensive transcriptional remodeling associated with aging and Alzheimer’s disease [10, 11, 12, 13, 14], while multiomic analyses have also identified changes in chromatin accessibility and regulatory programs [15, 16]. Using molecular data from healthy aging and multiregion AD cohorts [17, 18], we investigate whether transcriptional and chromatin accessibility variation across brain cell types exhibits a separable organization analogous to that observed in peripheral immune cells.

Here we establish that transcriptional and chromatin accessibility variation across brain cell types exhibits a separable organization in which variation in a shared molecular state is manifested across cell types and modalities through donor-independent linear mappings. We show that these mappings are shared across cohorts, remain largely invariant across age, sex, AD pathology and anatomical region, and are closely related to the molecular properties defining cell-type identity. We then use data from healthy brain aging to characterize how distinct cell-type-specific molecular changes associated with aging are related through the shared molecular state. Finally, using the multiregion AD cohort, we establish the extent to which the shared molecular state captures properties of the individual that are preserved across anatomically distinct brain regions and investigate how molecular changes associated with AD pathology are represented in this state.

## Results

We analyze two human brain single-nucleus multiome datasets comprising healthy donors from the Catching et al. study [17] and donors spanning a range of Alzheimer’s disease pathology from the Seattle Alzheimer’s Disease Brain Cell Atlas (SEA-AD) [18]. The Catching dataset includes 352 donors spanning adulthood with molecular measurements from the prefrontal cortex, while SEA-AD includes 84 donors with measurements across ten brain regions: the middle temporal gyrus (MTG), dorsolateral frontal cortex (DFC), medial entorhinal cortex (MEC), angular gyrus (AnG), frontoinsula (FI), hippocampus (HIP), inferior temporal gyrus (ITG), lateral entorhinal cortex (LEC), superior temporal gyrus (STG) and primary visual cortex (V1C). Both datasets provide measurements of gene expression and chromatin accessibility through single-nucleus RNA sequencing (snRNA-seq) and ATAC sequencing (snATAC-seq)^1^. In this analysis, we focus on six major cell types broadly represented across donors: excitatory neurons (ExN), inhibitory neurons (InN), astrocytes (Astro), microglia (MG), oligodendrocyte precursor cells (OPC) and oligodendrocytes (Oligo).

We define each unique combination of donor, brain region and cell type as a group. Within each group, RNA counts are library-size normalized, log transformed and averaged to obtain a mean expression profile. Chromatin accessibility is represented at the gene level by aggregating ATAC-seq signal from peaks within 10 kb of each gene’s transcription start site, following library-size normalization and log transformation. We retain groups containing at least 50 nuclei. To establish a common molecular feature space, we retain 20,693 genes represented in both datasets with nonzero mean expression in at least 50% of RNA profiles within each cohort.

For each donor, brain region and cell type, we obtain up to two molecular profiles, describing gene expression and chromatin accessibility. We define a molecular view, denoted by *v*, as a cell-type–modality combination (e.g., astrocyte ATAC-seq), with each molecular profile corresponding to a measurement of that view in a particular donor and brain region. Thus, up to twelve views are available per donor-region combination. These profiles constitute the primary units of analysis. We center molecular profiles relative to their corresponding cell-type means within each cohort, preserving molecular differences across anatomical regions. For RNA and ATAC separately, we perform PCA on the centered profiles, retaining the leading 300 principal components to obtain a common representation across cell types for each modality. The first 300 components capture 87% and 85% of the total RNA and ATAC variance, respectively. The availability of multiple molecular profiles for each donor allows us to investigate the extent to which information about molecular variation is shared across cell types and modalities.

### Molecular variation across cell types and modalities is separable

We first investigate the organization of molecular variation in the human brain by asking whether molecular variation in one view is predictive of variation in another. For each of the 132 directed pairs of molecular views in the Catching cohort, we learn a single linear transformation by ridge regression across training donors and apply it unchanged to held-out donors. This achieves a median Pearson correlation of 0.81 between predicted and observed molecular profiles (Fig. 1A). In contrast, randomly shuffling donor correspondence during training reduces the median correlation to 0.003. These results demonstrate that molecular variation across cell types and modalities is related through donor-independent linear transformations, with predictability critically dependent on matching profiles from the same individual.

**Figure 1:**
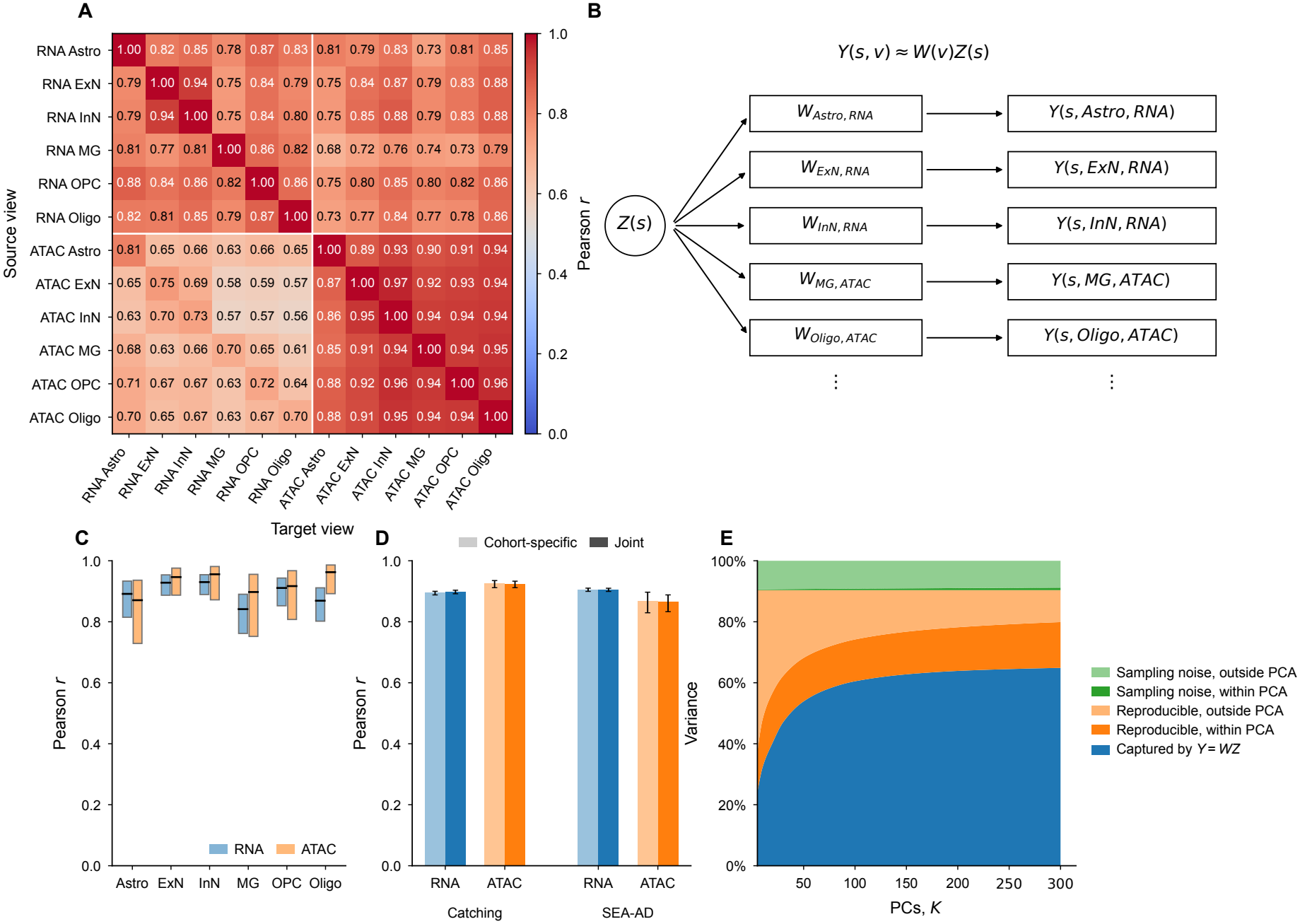
A shared molecular state captures coordinated transcriptional and chromatin variation across brain cell types, donors and cohorts. **(A)** Cross-cell-type and cross-modality prediction in held-out Catching donors using pairwise ridge regression. Values indicate median Pearson correlations across donors. **(B)** Schematic of the shared-state model, Y ≈ WZ, in which a common molecular state is expressed through cell-type- and modality-specific mappings. **(C)** Held-out prediction of RNA and ATAC profiles from the remaining molecular profiles in Catching using the learned mappings; boxes indicate donor interquartile ranges and median correlations. **(D)** Comparison of jointly learned and cohort-specific mappings across Catching and SEA-AD. Performance is summarized as the mean of cell-type median Pearson correlations, with donor-bootstrap 95% confidence intervals. SEA-AD ATAC measurements are restricted to MTG. **(E)** Split-half decomposition of molecular variance into reproducible variation captured by the model, residual reproducible variation, and measurement uncertainty as a function of retained PCA dimensionality. Analyses use donor-held-out cross-validation and K = q = 300 for the primary model.

The ability to predict molecular variation in one view from another indicates that substantial information about each donor is shared across cell types and modalities. Moreover, the donor independence of these transformations suggests that donor-specific molecular information can be separated from the relationships connecting the views. The existence of predictive relationships between every pair of views suggests that no particular view is privileged and that all views may reflect a common underlying molecular state. We formalize this hypothesis using a linear multi-view model [19], in which molecular variation across all 12 views is represented as

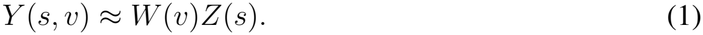

Here *Z*(*s*) represents a shared latent molecular state for a donor or donor-region *s* and *W* (*v*) maps that state to the molecular measurements of view *v* (Fig. 1B). Each molecular profile is represented by 300 principal component scores, yielding up to 3,600 molecular coordinates per donor-region combination. The model constrains variation across all these views to be represented by a single 300-dimensional molecular state. Importantly, *W* (*v*) depends only on the molecular view (cell type and modality), whereas *Z*(*s*) depends only on the donor or donor-region, thereby explicitly separating donor-specific molecular variation from the donor-independent mappings that specify how this variation is manifested across cell types and modalities.

If molecular variation across views reflects a common underlying state, it should be possible to infer this state from a subset of an individual’s molecular profiles and reconstruct the remaining profiles using the corresponding mappings. To test this hypothesis, we infer the shared state in held-out donors from available molecular profiles while excluding the target view. Using mappings learned exclusively from Catching, we obtain a median Pearson correlation of 0.91 and pooled *R*^2^ of 0.80 across 4,002 held-out predictions (Fig. 1C). Predictive performance is consistently strong across cell types and both molecular modalities, indicating that much of the molecular variation across views can be represented by a single shared molecular state.

We next investigate whether representing both cohorts within a common organizational framework compromises predictive performance. We compare a model jointly trained on Catching and SEA-AD with models trained separately on each cohort, using identical donor-held-out evaluation procedures. The joint model performs comparably to the cohort-specific models in both RNA and ATAC (Fig. 1D), demonstrating that a common set of mappings can accommodate molecular variation across both cohorts. We adopt this unified representation for subsequent analyses.

An important question is whether the shared-state representation captures a substantial fraction of the reproducible molecular variation in the data. Using independent nucleus split halves to distinguish reproducible variation from finite-sampling uncertainty, we decompose total molecular variance as a function of *K*, the number of principal components retained, with the dimensionality of the shared state set equal to *K* (Fig. 1E). At *K* = 300, the model captures 72% of total reproducible molecular variance, corresponding to 81% of reproducible variation within the retained PCA representation. The fraction of molecular variance captured by the model increases with *K*, indicating that the shared molecular information is not restricted to a small number of dominant principal components. Together, these findings demonstrate that a relatively simple separable organization accounts for most of the reproducible transcriptional and chromatin accessibility variation across brain cell types.

### The invariance of molecular mappings and cell-type identity

Having established that molecular variation across brain cell types exhibits a separable organization, we next seek to characterize the biological properties of its two defining components, *W* and *Z*. We begin by characterizing the biological properties of the mappings *W*, which specify how variation in the shared molecular state is manifested across cell types and modalities. The donor independence of these mappings and their consistency across cohorts suggest that they remain largely invariant across biological conditions. We test this hypothesis by comparing mappings learned from groups defined by age and sex in Catching, and local AD pathology and brain region in SEA-AD, evaluating their performance on identical held-out molecular profiles (Fig. 2A). Mappings transfer across age, sex and AD pathology with little loss in predictive performance. Transfer across anatomical regions incurs a larger reduction in predictive performance, from 0.86 to 0.74. However, this reduction can be attributed to systematic regional differences in molecular variation that limit the identifiability of the mappings, without requiring regional differences in the mappings themselves.

**Figure 2:**
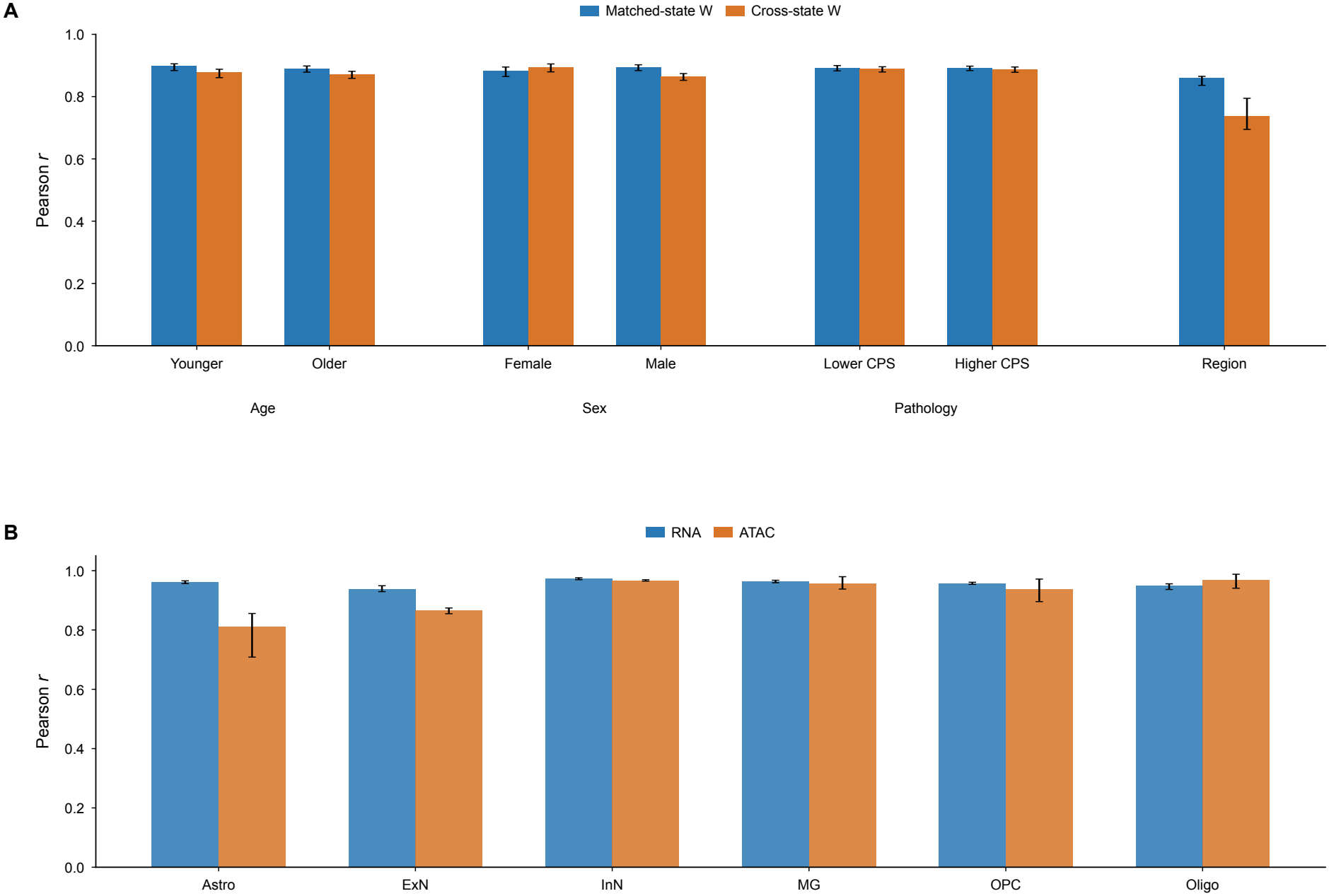
Cell-type-specific molecular mappings are largely invariant across biological states and encode cell-type identity. **(A)** Transferability of the mappings W across age, sex, AD pathology, and brain regions. Models trained in matched versus alternative biological strata are evaluated on identical held-out molecular profiles. Bars show Pearson correlations between predicted and observed RNA/ATAC profiles. Error bars indicate donor-bootstrap 95% confidence intervals, except for regional transfer, which shows the median and interquartile range across ten regions. **(B)** Reconstruction of cell-type-specific molecular identity using mappings learned from molecular variation around cell-type means. The mean molecular contrast of each held-out cell type is predicted from the remaining five cell types using the relationship *µ_c_* − *µ_ref_* ≈ (*W_c_* − *W_ref_*) *h*. Bars show median Pearson correlations across molecular PCs, with interquartile ranges across cross-validation folds and anatomical contexts. Median correlations were 0.96 for RNA and 0.94 for ATAC. Analyses use K = q = 300 and five donor-held-out cross-validation folds.

Within each modality, the donor-independent mappings *W_c_* depend on cell type but are largely invariant with respect to other biological variables. This raises the question of whether the molecular properties that define cell types are related to the organization of molecular covariation across them. Although the mappings are learned exclusively from molecular variation around cell-type means, we find they also capture the molecular differences between cell-type means. Specifically, differences between cell-type mean profiles can be reconstructed from differences between their corresponding mappings according to *µ_c_* − *µ*_ref_ ≈ (*W_c_* − *W*_ref_) *h*, where the reference is defined by averaging over the remaining cell types. Subtracting the reference mean removes molecular baseline common to all cells, isolating molecular differences between cell types. Geometrically, *h* locates a common latent origin from which these differences can be reconstructed through the corresponding mappings (Methods). For each target cell type, we estimate *h* from the remaining five cell types and reconstruct the target mean molecular contrast using its corresponding mapping (Fig. 2B). Reconstruction achieves median Pearson correlations of 0.96 for RNA and 0.94 for ATAC, accounting for 90% and 81% of the total squared molecular contrasts in PCA space, respectively. Reconstruction accuracy is substantially diminished when donor correspondence is disrupted during model fitting or when the relative alignment of the mappings is disrupted (Methods).

Together, these findings indicate that the relationships linking variation in gene expression and chromatin accessibility across cell types remain largely invariant despite differences in biological state. The correspondence between cell-type mean molecular profiles and the mappings describing variation around these means extends beyond the conventional mean-variance relationship [20]; it depends on the organization of molecular covariation across cell types. Thus, the biological processes that maintain cell identity by establishing distinct patterns of gene expression and chromatin accessibility may also constrain how these molecular properties vary across individuals.

### Brain aging and the shared molecular state

The ability to describe molecular variation across biological contexts using a model with largely invariant mappings *W* suggests that biological differences among individuals are reflected in the shared molecular state *Z*. We first determine how chronological age is related to individual molecular profiles and then examine how this information is represented in the shared state.

To characterize how molecular variation is related to age, we analyze 332 donors from the Catching cohort with reported ages below 89 years^2^. For each cell type and modality, we independently predict chronological age from its 300 molecular principal component scores using ridge regression with donor-held-out cross-validation (Fig. 3A). Age is strongly predictable from transcriptional profiles across all six major cell types, with somewhat weaker but substantial predictive information also present in chromatin accessibility. Averaging predictions across available molecular views yields a Pearson correlation of 0.92, *R*^2^ of 0.81 and mean absolute error of 6.6 years.

**Figure 3:**
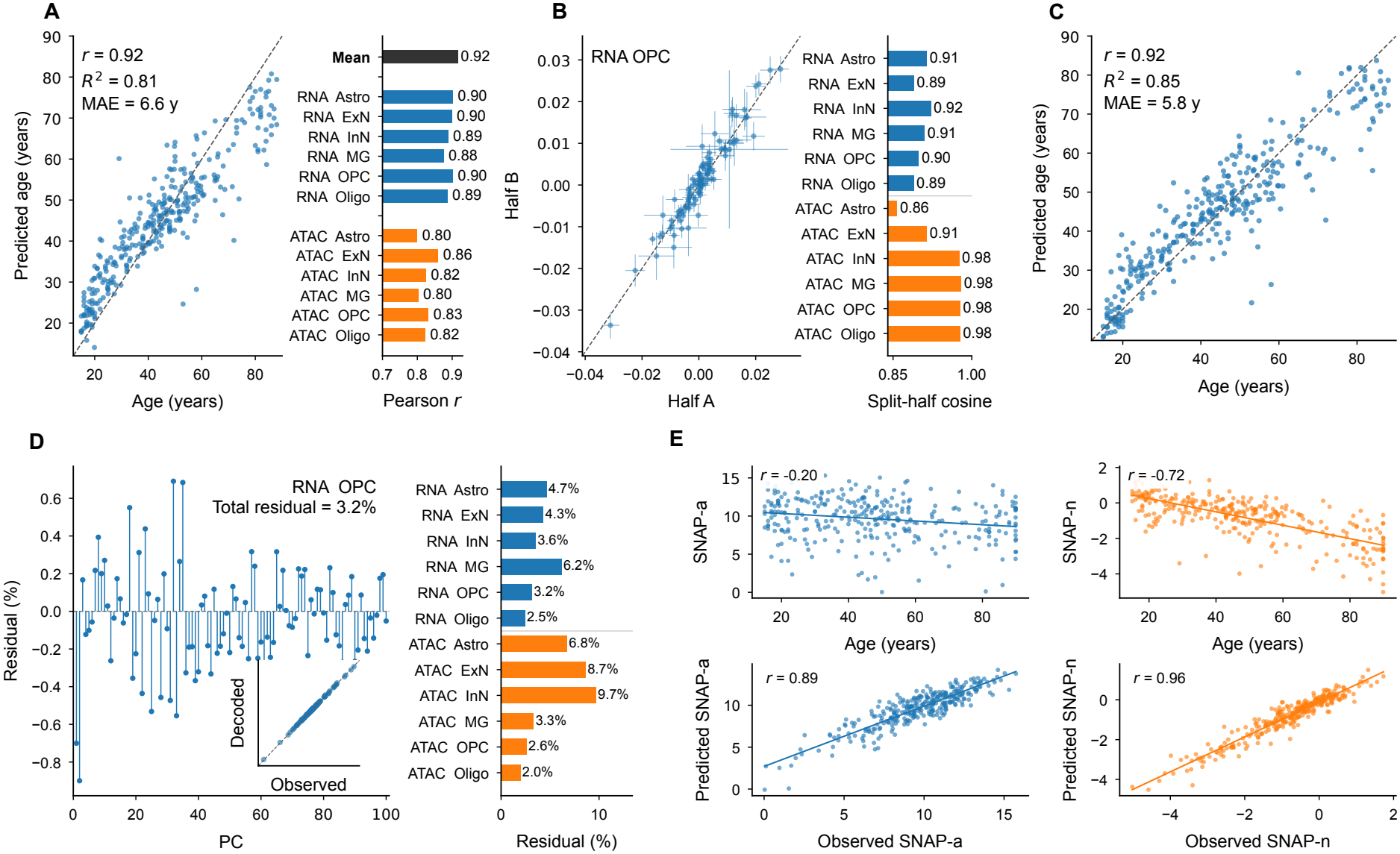
Brain aging is encoded in a shared molecular state across cell types and modalities. (A) Donor-held-out prediction of chronological age from individual RNA and ATAC profiles in Catching, alongside consensus predictions averaged across available views (Pearson *r* = 0.92). (B) Reproducibility of cell-type-specific molecular aging trajectories across 50 random donor splits. For clarity, the scatterplot shows independently estimated age coefficients for the first 100 RNA principal components in OPCs, while the summary reports median cosine similarities calculated across all 300 components for each molecular view. (C) Prediction of chronological age from the shared donor state Z using cross-validated ridge regression (*r* = 0.92, *R*^2^ = 0.85). The molecular representation was fitted using all donors; only the age predictor was cross-validated. (D) Reconstruction of cell-type-specific RNA and ATAC aging trajectories by decoding the shared age-associated direction through W. Residual magnitudes are expressed relative to the observed trajectory norm (median 4% across views). The representative OPC residual plot shows the first 100 principal components; all summary statistics use 300 components. (E) Recovery of the published SNAP-a and SNAP-n transcriptional aging programs from molecular states inferred without astrocyte or excitatory-neuron measurements. Correlations between observed and reconstructed scores were 0.89 and 0.96, respectively, in held-out donors. Analyses use K = q = 300; panels A–D restrict Catching donors to ages below 89 years.

While predicting age establishes that information about aging is distributed across molecular views, it does not directly characterize the molecular changes associated with aging. To characterize these changes, we reverse the regression, treating chronological age as the predictor and estimating the age dependence of each molecular principal component. The resulting regression coefficients define an age-associated direction in PCA space for each molecular view. These directions are highly reproducible across independent donor subsets (median cosine similarities of 0.86–0.98; Fig. 3B), indicating that they capture consistent patterns of age-associated molecular variation rather than idiosyncratic differences among donors.

We next examine the extent to which the shared molecular state *Z* accounts for the age-related information and distinct molecular trajectories identified in individual molecular views. Chronological age is strongly predictable from the shared molecular state *Z*, with cross-validated ridge regression achieving a Pearson correlation of 0.92, *R*^2^ of 0.85 and mean absolute error of 5.8 years (Fig. 3C). To identify the direction in latent space associated with aging, we regress each component of *Z* on chronological age. We then apply the corresponding mappings *W* to recover the cell-type- and modality-specific molecular trajectories and compare them with those estimated directly from each molecular view. Across the 12 molecular views, trajectories inferred from the shared molecular state and those estimated directly from molecular profiles exhibit a median cosine similarity of 0.999, with a median residual magnitude of approximately 4% of the observed trajectory (Fig. 3D). Thus, the distinct molecular trajectories of aging across cell types and modalities can be accurately described by variation along a single direction in the shared molecular state, expressed through the corresponding mappings *W*.

We extend these analyses from PCA space to gene space to determine whether the shared molecular state captures biologically interpretable transcriptional variation. Specifically, we examine two independently characterized transcriptional programs, SNAP-a and SNAP-n. These programs were originally identified in astrocytes and neurons, respectively, in a separate cohort [21]. We qualitatively reproduce the previously reported decline of both programs with age in the Catching cohort (Fig. 3E). If molecular variation across cell types reflects a shared molecular state, it should be possible to recover these cell-type-specific transcriptional programs from molecular measurements of other cell types. For each held-out donor, we infer *Z* while excluding both RNA and ATAC measurements from astrocytes and excitatory neurons. We then reconstruct their transcriptional profiles from *Z* and calculate the SNAP program scores. Across 311 held-out donors, reconstructed scores closely match the observed values, with Pearson correlations of 0.89 for SNAP-a and 0.96 for SNAP-n (Fig. 3E). These findings demonstrate that independently characterized cell-type-specific aging programs can be recovered from a shared molecular state inferred entirely from other cell types.

Together, these results suggest that the diverse molecular manifestations of brain aging, from broad transcriptional and chromatin accessibility changes to specific transcriptional programs, reflect coordinated variation in a shared molecular state. Although *Z* is learned from molecular variation across donors without reference to age, it captures the distinct molecular changes associated with aging across cell types. Brain aging thus illustrates how the molecular manifestations of a particular biological process can be described by variation in molecular state within a largely invariant multicellular molecular organization.

### Molecular state across brain regions and in Alzheimer’s disease

Having established that the shared molecular state captures coordinated molecular variation associated with healthy aging, we next characterize its biological properties using the multiregion SEA-AD cohort. These data allow us to investigate the organization of molecular variation across individuals and anatomical regions and its relationship to AD.

We first examine whether donor-specific molecular information is preserved across anatomical regions despite differences in their cellular composition and functional specialization. Comparing molecular states from individual regions with consensus states constructed from the remaining regions of each donor yields a held-out donor identification accuracy of 99.1% (524/529), compared with 1.2% expected by chance (Fig. 4A). Similarly, individual brain regions exhibit characteristic molecular signatures, enabling all ten regions to be correctly identified across independent groups of donors. To quantify these distinct sources of variation in *Z*, we analyze 32 donors with measurements from all ten regions, accounting for measurement uncertainty using independent nucleus split halves (Methods). Donor-specific and anatomical components account for 48% and 17% of reproducible molecular variation, respectively, while the remaining 35% reflects variation specific to individual donor-region combinations.

**Figure 4:**
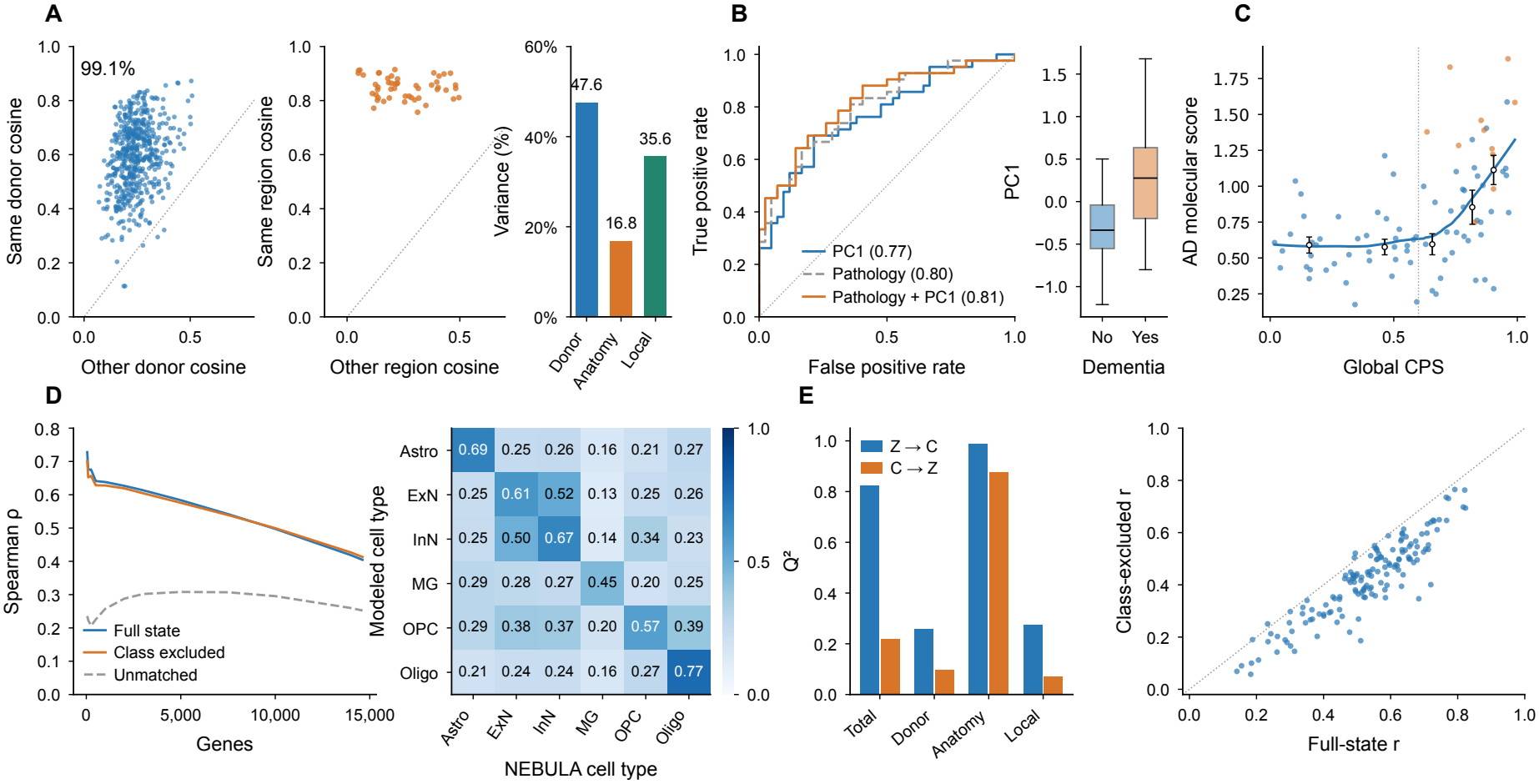
The shared molecular state captures individual, anatomical and AD-associated biological variation. **(A)** Donor and regional retrieval using cosine similarity, and noise-corrected decomposition of molecular state variance across 32 donors and ten brain regions. **(B)** Dementia classification using molecular PC1, neuropathological and demographic measurements, and their combination. Box plots show molecular PC1 scores by dementia status. **(C)** Held-out molecular displacement along the AD-associated direction versus global CPS, with LOWESS smoothing and bootstrap standard errors of binned medians. Orange points denote severely affected donors. **(D)** Correspondence between modeled and published AD-associated transcriptional changes with and without molecular measurements from the target cell type. Genes are ranked by expression coverage. The heatmap shows target-excluded correspondence across cell types for 1,000 genes per reference cell type. **(E)** Bidirectional prediction of molecular state and cellular composition. Bars show held-out *Q*^2^ values, calculated relative to the variance of each component separately. The scatter plot compares within-region abundance prediction correlations with and without molecular measurements from the corresponding broad cell type.

We next examine how variation in clinical and neuropathological measures of AD is reflected in the shared molecular state. The preservation of donor-specific molecular information across brain regions motivates constructing a donor-level molecular state by averaging the available regional states. We perform PCA on these donor-level states and find that the leading principal component of *Z*, identified without reference to phenotype, is strongly associated with clinical and neuropathological measures of AD. This observation indicates that AD-associated variation substantially structures interindividual variation in molecular state. In particular, the first principal component alone discriminates donors with and without dementia with a cross-validated AUC of 0.77 (Fig. 4B). A model based on neuropathological measurements and demographic covariates achieves an AUC of 0.80, which increases only modestly to 0.81 upon inclusion of the first molecular principal component, suggesting substantial overlap in the dementia-related information captured by neuropathology and the first molecular principal component.

We next characterize molecular variation associated with SEA-AD’s global continuous pathology score (CPS) [16, 18]. To distinguish pathology-associated molecular variation from variation associated with age and other covariates, we regress the donor-level molecular states on global CPS, adjusting for age, sex and postmortem interval. The resulting CPS regression coefficients define a pathology-associated direction in latent space. Molecular displacement along this direction in held-out donors exhibits a nonlinear relationship with pathological burden, with relatively modest displacement at lower pathological burden followed by more pronounced displacement at advanced pathology (Fig. 4C). This pattern may represent a molecular counterpart of the transition toward more pronounced neuropathological changes at CPS values of approximately 0.4–0.6 reported by Gabitto et al. [16].

As with healthy aging, we ask whether the distinct transcriptional changes associated with AD across cell types can be described by a single pathology-associated direction in the shared molecular state. For each cell type, we reconstruct pathology-associated changes in gene expression from this direction in *Z* using the corresponding mapping *W*. We compare these changes with previously reported cell-type-specific differential-expression results from SEA-AD [18]. Reconstructed changes exhibit substantially greater correspondence with published changes in matching than in unmatched cell types across thousands of genes (Fig. 4D). Importantly, this correspondence is largely preserved when RNA and ATAC measurements from the target cell type are excluded from inference of the shared state. Thus, the distinct pathology-associated transcriptional changes characteristic of individual cell types can be recovered even when those cell types are entirely excluded from inference of the shared molecular state.

Finally, we investigate the relationship between molecular variation within cell types and variation in cellular composition. Notably, the shared molecular state is inferred from mean molecular profiles without explicit information about cellular composition. Using donor-held-out ridge regression, we predict the relative abundances of 151 cellular supertypes from *Z* and vice versa, evaluating predictive performance separately for the donor-specific, anatomical and local components. Anatomical variation is particularly well predicted in both directions, with coefficients of determination (*Q*^2^) of 0.99 for predicting cellular composition from molecular state and 0.88 for the reverse prediction (Fig. 4E). The shared molecular state accounts for 26% and 28% of donor-specific and local variation in cellular composition, while cellular composition accounts for only 10% and 7% of the corresponding variation in molecular state. Predictive information about cellular abundance is retained even when measurements from the corresponding broad cell type are excluded from inference of *Z*. Thus, molecular variation within cell types captures substantial information shared across cell types that cannot be recovered from cellular composition alone.

Together, these findings demonstrate that the shared molecular state captures biological variation across individuals and anatomical regions, including variation associated with dementia, AD pathology and cellular composition. As with healthy aging, the diverse cell-type-specific transcriptional manifestations of AD can largely be described by variation in molecular state within a largely invariant multicellular molecular organization.

## Discussion

Here we identify a separable organization of molecular variation in the human brain. Most of the reproducible variance in gene expression and chromatin accessibility across cell types can be represented by a shared molecular state and cell-type- and modality-specific linear mappings. Importantly, the mappings specifying this organization remain largely invariant across donors, cohorts, age, sex, AD pathology and anatomical region, while cell-type-specific molecular changes associated with aging and AD are captured by variation in the shared molecular state. Our findings extend observations of coordinated molecular variation across cell types [22, 23, 24] by revealing its separable organization. We previously identified the same organization in peripheral immune cells, describing transcriptional responses to *in vitro* perturbations and longitudinal changes *in vivo* [8]. The recurrence of this organization in two biologically distinct systems suggests that separability may reflect a more general organizing principle of multicellular biology.

A striking consequence of this organization is that molecular changes associated with individual cell types can be recovered from molecular measurements of other cell types. We demonstrate this for previously characterized aging programs and AD-associated transcriptional changes. To the extent that variation in gene expression and chromatin accessibility captured by the shared molecular state contributes to cellular function, our findings suggest that functional variation may be coordinated across cell types. This potential coordination has implications for the interpretation of cell-type-specific molecular associations, which often provide a starting point for investigating the mechanisms linking cellular activity to organismal phenotypes. The extensive sharing of molecular information across cell types raises the possibility that the relevant causal mechanisms may not be confined to the cell type in which an association is identified. How causal relationships between cellular molecular changes and organismal phenotypes should be interpreted in the context of this multicellular organization remains an open question. The evolution of complex multicellularity entailed both cellular specialization and multicellular coordination to accommodate the functional interdependencies created by division of labor [25, 26]. The separable organization we identify suggests one way in which specialization and coordination can coexist, with the molecular state of the individual manifested differently across cell types. Given these functional interdependencies, multicellular organization may not simply emerge from the collective activity of cells but may itself constrain their activity. Understanding the mechanistic basis of this organization may therefore require investigating reciprocal causation across biological scales [27]. Our findings reveal an explicit quantitative relationship between cellular and individual-level molecular variation, providing a framework for investigating the mechanisms connecting these scales.

The separable organization we observe does not necessarily require separability of the underlying biological mechanisms. Nevertheless, the invariance of the mappings *W* suggests that their mechanistic basis may be investigated without first fully characterizing the diverse biological factors driving variation in *Z*. The observation that mappings learned solely from donor-level variation also reconstruct the substantially larger molecular differences between cell types (Fig. 2B) may provide an important clue to their relative invariance. Lineage-determining transcription factors establish cell-type-specific regulatory landscapes that not only maintain cellular identity but also constrain molecular responses to biological signals [28, 29, 30, 31]. Although chromatin accessibility can undergo substantial remodeling in response to such signals [32], such remodeling does not necessarily imply a change in the regulatory constraints underlying cellular identity. Indeed, our findings indicate that systematic molecular variation associated with aging and AD, including variation in chromatin accessibility, can largely be represented by variation in the shared molecular state *Z*. Thus, the regulatory mechanisms maintaining cellular identity may help explain the relative invariance of the mappings *W*.

Our observations constrain possible mechanisms underlying the separable organization but do not identify them. Targeted perturbations of the regulatory machinery specifying and maintaining cellular identity could help determine whether this machinery also contributes to the organization of molecular variation across cell types. Whether the organization identified from molecular variation across individuals also describes molecular changes within individuals over time, as demonstrated in peripheral immune cells [8], remains an open question in the brain. Given that our analysis is restricted to mean molecular profiles from six broad cell types, further work is needed to determine whether our findings extend to finer cellular populations and molecular variation among individual cells.

The observation that molecular state varies within a largely invariant multicellular molecular organization in both the brain and peripheral immune system suggests a general organizing principle of multicellular biology. By separating variation in molecular state from the relationships that specify its manifestation across cell types, our findings provide a basis for investigating the mechanisms underlying multicellular integration without the need to exhaustively characterize the biological processes that shape molecular state.

## Materials & Methods

### Datasets

#### Catching healthy-aging brain multiome dataset

We analyze the Catching brain multiome dataset [17] to characterize donor-level molecular variation across healthy aging. The retained model population comprises 352 donors. RNA expression and chromatin accessibility are represented in six broad cell classes: astrocytes (Astro), excitatory neurons (ExN), inhibitory neurons (InN), microglia/immune cells (MG), oligodendrocyte precursor cells (OPC), and oligodendrocytes (Oligo). Each cell-class–modality combination defines a molecular view, giving twelve possible views per donor. Groups containing fewer than 50 nuclei are excluded. Donors are retained if at least four molecular views are available. The primary aging analyses are restricted to donors with finite chronological age below 89 years; this restriction yields 332 donors. The SNAP analyses retain the finite-age population subject to their additional source-view requirements.

#### SEA-AD brain multiome dataset

We analyze SEA-AD data from 84 donors spanning Alzheimer’s disease (AD) pathology [16, 18]. The fitted molecular model includes RNA profiles from ten regions: middle temporal gyrus (MTG), dorsolateral frontal cortex (DFC), medial entorhinal cortex (MEC), angular gyrus (AnG), frontoinsula (FI), hippocampus (HIP), inferior temporal gyrus (ITG), lateral entorhinal cortex (LEC), superior temporal gyrus (STG), and primary visual cortex (V1C). ATAC profiles are available in MTG. The retained population comprises 529 donor–region observations. The same six broad cell classes and minimum group size of 50 nuclei are used, and each retained donor–region observation has at least four observed views. Unavailable assays are treated as missing observations.

Donor-level and regional pathology measurements are taken from the supplied SEA-AD metadata. We use the SEA-AD global continuous pathology score (CPS) for donor-level analyses, and regional Local CPS for the mapping-transfer analysis. Original neuronal and non-neuronal count tables and published NEBULA differential-expression statistics provide the composition outcomes and transcriptional reference effects, respectively.

### Construction of donor-level molecular profiles

For Catching, the observation unit is a biological donor. For SEA-AD, it is a biological donor within a brain region. We write these units as *s* = *d* and *s* = (*d, r*), respectively, and denote a molecular view by *v* = (*c, m*), where *c* is cell class and *m* is RNA or ATAC.

Profiles are constructed from per-nucleus library-size-normalized, log-transformed measurements. Counts are scaled to a total of 10,000 per nucleus and transformed as log(1 + *x*) before averaging within donor–region–cell-class groups. For ATAC, the existing sparse feature-to-gene mapping is applied to the normalized, log-transformed accessibility measurements, and the resulting gene-linked features are averaged within groups. We retain the established broad-class assignments; in the molecular preprocessing, the SEA-AD MG profiles pool the Immune subclasses according to the existing harmonization. Published differential-expression and abundance annotations are independently aligned to the six modeled cell classes using the SEA-AD supertype taxonomy.

Features are aligned across source datasets using stable gene identifiers after removing version suffixes. Among the harmonized candidate genes, we retain genes with nonzero RNA mean expression in at least 50% of eligible RNA profiles within each cohort. After excluding the 13 mitochondrially encoded protein-coding genes, this yields 20,693 shared gene-linked features. The feature universe is fixed before cross-validation. Thus, held-out validation refits the numerical molecular representation and model within training donors, conditional on this previously selected feature universe. The retained matrices contain 5,151 RNA profiles and 2,436 ATAC profiles across the two cohorts.

### Assay-chemistry calibration

SEA-AD contains profiles generated using different single-nucleus RNA and ATAC assay chemistries. We estimate additive chemistry offsets using matched donor–region–cell-class profiles generated with both a reference Multiome assay and an alternative chemistry. For RNA, 10x v3.1 is calibrated against Multiome using MTG and DFC, and 10x v3.1 HT using V1C; for ATAC, 10x ATAC v1.1 is calibrated against Multiome using MTG. Calibration pairs require at least 50 nuclei in each assay. Six DFC donors (H20.33.001, H20.33.005, H20.33.008, H20.33.019, H20.33.026 and H20.33.027) are excluded from the DFC v3.1 calibration only, according to the calibration exclusions; their eligible profiles remain in the molecular analysis.

For each modality, cell class and alternative chemistry *a*, we calculate the alternative-minus-reference mean molecular profile within matched pairs, average differences across paired regions within each donor, and average the resulting differences across donors to estimate *δ_c,m,a_*. For a SEA-AD profile *X*(*s, v*), we define the chemistry-adjusted profile

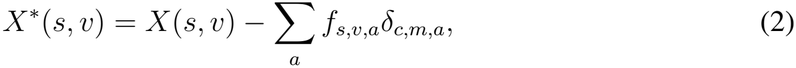

where *f_s,v,a_* is the fraction of contributing nuclei generated with chemistry *a*. Offsets are shared across anatomical regions rather than separately estimated for each region. This includes transport of the HT offset estimated in V1C to ITG and STG; this cross-region calibration assumption is not independently verified. Catching profiles are unchanged. For each outer fold, all calibration pairs from held-out biological donors are excluded across all regions; the resulting training offsets are applied to both training and test profiles. No additional anatomical centering, vendor-batch correction or quality-covariate regression is applied.

### Principal-component representation of molecular variation

Within each modality, adjusted profiles are centered separately within cohort and cell class, pooling anatomical regions within SEA-AD. Let *µ_h,c,m_* denote the corresponding adjusted mean for cohort *h*. The centered profile is

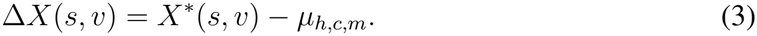

Thus, regional molecular differences remain in the input representation; centering is not performed separately by brain region. These quantities describe molecular deviations from cohort–cell-class baselines, not within-donor longitudinal changes.

RNA and ATAC are represented using separate principal-component analyses (PCA), each pooling the eligible centered profiles for that modality across cohorts and cell classes. The primary analysis retains *K* = 300 components per modality, fitted by double-precision eigendecomposition of the observation Gram matrix, with feature-space components recovered from the original centered matrix. The resulting scores are

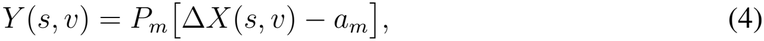

where *P_m_*∈ R*^K×G^* contains the modality-specific PCA loadings and *a_m_* is the PCA mean. Component scores are not whitened, standardized or rescaled. RNA and ATAC therefore retain their separate coordinate systems and empirical variance scales.

For descriptive full-data analyses, chemistry calibration, centering and PCA use all eligible training observations in the full fit. For molecular cross-validation, these transformations are fitted only to the training donors and applied unchanged to held-out donors. Component orthonormality, decreasing explained variance, score covariance and reconstruction consistency are checked for both modalities in the full fit and each of the five donor folds.

### Donor-level cross-validation

The primary molecular analyses use five donor-disjoint folds. Donors are sorted within cohort and assigned using shuffled five-fold splitting, with seed 123 for Catching and 124 for SEA-AD. All regional observations from a SEA-AD donor remain in the same fold. Observation eligibility is established before centering and PCA. For each outer fold, the joint molecular model is fitted using training donors from both cohorts; cohort-specific models are also fitted using only the corresponding cohort’s training observations. Joint and cohort-specific models use the same outer-training molecular representation and are evaluated on identical held-out observation–target pairs.

Unless explicitly specified below, molecular fitting gives equal weight to each observed profile and does not balance cohorts or inversely weight donors with multiple regions. Donor weighting used for particular downstream regressions is defined separately. The full-data representation and the donor-held-out molecular representation are kept distinct throughout the analyses.

### Direct cross-view coordination

Direct cross-view prediction is evaluated in Catching across all 132 directed pairs of distinct views. For source view *v_s_* and target view *v_t_*, we fit the affine ridge mapping

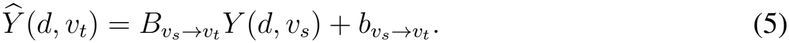

The ridge penalty is fixed at 10, with an intercept and no coordinate standardization. Each fit uses paired source and target profiles from the outer training donors in the saved training-fold PCA basis. Accuracy is the Pearson correlation across the 300 coordinates of the predicted and observed target profile for each held-out donor, summarized by the median for each directed view pair.

A donor-correspondence control independently shuffles target training labels relative to source profiles within each outer training set. The mapping is refitted for five seeded shuffles and evaluated against the unchanged, correctly matched test profiles. The control for each directed pair is the mean of its five shuffled-fit median correlations. This control disrupts training correspondence while preserving the molecular vectors and outer test population.

### Shared-state model

For observation *s* and view *v*, we model the molecular coordinates as

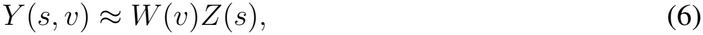

where *Z*(*s*) ∈ ℝ*^q^* is the shared molecular state and *W* (*v*) ∈ ℝ*^K×q^* is the cell-class- and modality-specific mapping. The primary model uses *K* = *q* = 300. Thus, the model does not reduce the dimension of an individual molecular profile; it constrains multiple cellular and molecular profiles to be represented by a single shared state. In SEA-AD, separate regional observations have separate state vectors *Z*(*d, r*), while sharing the view-specific mappings.

The fitted objective is

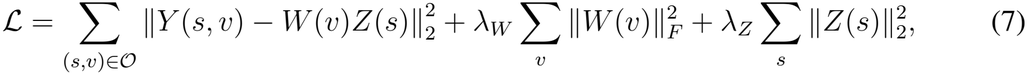

where O contains the observed observation–view combinations. Missing views contribute no reconstruction term. Available coordinates receive equal weight; split-half measurement uncertainties are not used as inverse-variance fitting weights. We set *λ_W_* = *λ_Z_*= 1 and fit by alternating ridge updates for *W* and *Z*, starting from seeded Gaussian state coordinates. The primary model uses 100 alternating iterations, one initialization, and seed 123. Neither view coordinates nor state coordinates are standardized.

Orthogonal rotations of the fitted states and mappings preserve predictions and both penalties. During fitting, the state coordinates are orthogonally canonicalized. For coordinate comparisons across fits, the saved pipeline additionally aligns gene-space mappings to a seeded, data-independent Gaussian anchor using orthogonal Procrustes rotation. This alignment does not use held-out molecular profiles. Individual state axes are interpreted conditional on the fitted coordinate convention; the shared state is a statistical representation of molecular variation rather than an identified causal mechanism.

### Inference of molecular state from observed views

With fitted mappings held fixed, state inference solves a ridge problem using the available source views S:

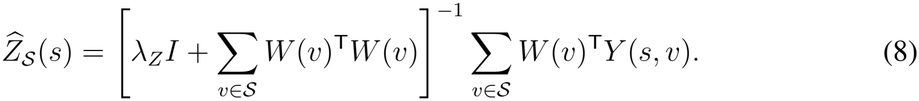

The prediction for target view *v_t_* is

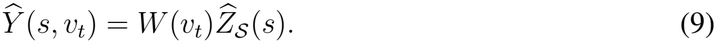

For target-held-out molecular prediction, *v_t_* is excluded from S and at least three other observed views are required. Excluding a target view removes the specified cell-class–modality combination; it does not automatically remove the same cell class in the other modality. Analyses that exclude an entire cell class or multiple classes state those exclusions explicitly. The primary pipeline uses this fixed-mapping ridge inference directly and does not average separately trained single-view encoders.

### Held-out molecular prediction and cohort transfer

In each outer fold, molecular profiles of test donors are projected using training-derived centering means and PCA. Their shared states are inferred from the non-target views, and the target is decoded using the training-fitted mapping. Prediction accuracy is calculated for each observation–target pair as Pearson correlation across molecular coordinates. Joint and cohort-specific models are compared on exactly matched held-out targets using identical source-view requirements.

For cohort–modality summaries, we first calculate the median correlation within each of the six target cell classes and then average the six medians. Paired 95% percentile intervals are obtained from 1,000 bootstrap resamples of biological donors, retaining each sampled donor’s regions and views. SEA-AD RNA performance is also summarized separately for all ten regions; SEA-AD ATAC evaluation is confined to MTG. These regional evaluations apply the fitted models without fitting additional regional decoders.

### Molecular-variance decomposition and measurement uncertainty

Measurement uncertainty is assessed using five independent nucleus split pairs. Within each eligible molecular group, nuclei are assigned to complementary subsets *A* and *B* using reproducible physical-nucleus identifiers. Assignments are shared across paired assays when the nucleus identities correspond. Group eligibility is defined from the full group; actual half-sample sizes enter the uncertainty calculation. Half-sample profiles are constructed using the same normalization and transformation as the full profiles. Chemistry offsets estimated from the outer training donors are applied using each half’s own contributing assay fractions, before applying the outer-training centering means and PCA. This preserves the nucleus-count-weighted reconstruction of the adjusted full profile.

Let *A_i_* and *B_i_* denote gene-space half-sample profiles after subtraction of their outer-training reference, with *n_A,i_* and *n_B,i_* contributing nuclei. For each split, reproducible molecular variation and full-sample measurement noise are estimated as

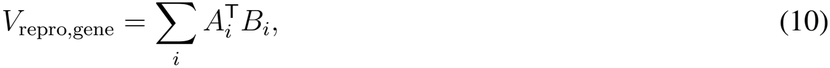

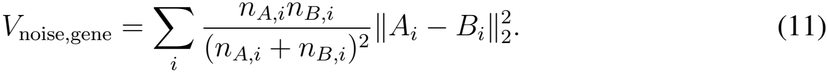

The noise coefficient is 1*/*4 for equal halves. The same quantities are calculated within the retained PCA space. To estimate reproducible variation left unexplained by the shared model, states are inferred separately from each half while excluding the target view. If 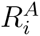 and 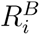 are the resulting target prediction residuals,

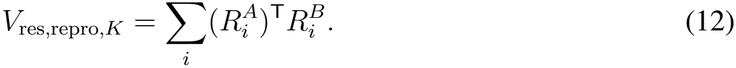

Captured reproducible variation is *V*_repro_*_,K_* −*V*_res,repro_*_,K_*. We partition total estimated gene-space variation, *V*_repro,gene_ + *V*_noise,gene_, into captured reproducible variation, residual reproducible variation within the PCA space, reproducible variation outside that space, measurement noise within the space, and noise outside it. Components are calculated separately for each split and averaged; finite-sample negative estimates are retained rather than clipped.

Sensitivity is evaluated at *K* = *q* ∈ {5, 10, 20, 30, 50, 75, 100, 150, 200, 250, 300} using the corresponding leading molecular components and the same donor folds. The primary 300-dimensional analysis reuses the saved outer-fold mappings exactly; lower-dimensional shared-state models are refitted using 100 ALS iterations. All settings are evaluated on the same eligible target population.

### Stability of mappings across age, sex, pathology, and region

Mapping stability is assessed by comparing mappings fitted within and across biological strata on identical held-out target profiles. Catching age groups are defined by the median age, and sex transfer is evaluated among donors annotated male or female. These analyses use both RNA and ATAC. SEA-AD pathology groups are defined by the median regional Local CPS across donor–region observations and use RNA only. An individual donor may contribute regions in both pathology groups, but all of that donor’s regions remain in a single outer fold. Missing Local CPS excludes an observation only from the pathology comparison.

These sensitivity fits use *K* = *q* = 300, both ridge penalties equal to 1, seed 123, and 100 alternating iterations. They retain the outer-training chemistry calibration, centering and PCA representation from the primary model. Consequently, they assess transfer of *W* conditional on that representation, rather than complete preprocessing transfer to an unseen stratum.

For each SEA-AD target region, matched-region and cross-region mapping fits use the same training donors. The matched fit uses each donor’s target-region RNA profile; the cross-region fit uses one uniformly sampled eligible profile from another region of the same donor. Cross-region sampling is repeated 20 times. Predictions for each held-out target are averaged at the level of its prediction correlation across these replicates before summary. RNA-only fits require at least four available RNA views. All ten model regions are tested. Within each comparison, states are inferred with the target view excluded and at least three source views available.

Performance is summarized as the mean of target-view median correlations. Paired donor bootstraps retain all regions and views of each donor. The final regional display reports the median and interquartile range across the ten named regions; these regional estimates are descriptive summaries, not independent donor replicates. Transfer performance evaluates the tested regularized mappings and does not establish exact equality of mappings under every biological condition.

### Reconstruction of cell-type mean molecular contrasts

The shared-state model describes molecular variation relative to cell-type baselines. Within a given modality and anatomical context, expressing the molecular profiles and latent states relative to their corresponding context-specific means, the model can be written in molecular PC coordinates as

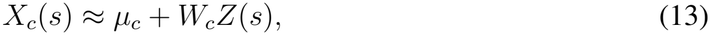

where *X_c_*(*s*) is the molecular profile of cell type *c* in individual *s*, *µ_c_* is the corresponding mean profile, and *Z*(*s*) here denotes the deviation of the shared state from its context mean. Thus, the mappings *W_c_* describe how displacements from the latent origin are manifested relative to the molecular origin of each cell type. We investigate whether these molecular origins can themselves be represented using the same mappings, such that

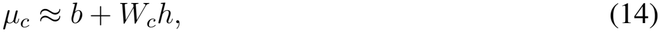

where *b* is a molecular baseline common to the cell types and *h* locates the origin of the centered latent representation. If this relationship holds, the model admits the extended representation *X_c_*(*s*) ≈ *b*+*W_c_*[*h*+*Z*(*s*)], in which the same mappings describe both cell-type mean differences and molecular variation around these means. This relationship is not imposed by the original model: arbitrary additive shifts of the molecular profiles of each cell type leave the centered molecular variation used to learn *W* unchanged.

To test this hypothesis, we reconstruct the mean molecular contrast of each cell type from the remaining five cell types. For each outer fold, modality and cohort–region combination, mean molecular profiles are estimated from the original normalized held-out profiles and projected onto the training-fold PCA loadings. These profiles are not replaced by the chemistry-adjusted deviations used to fit the mappings. The modality-specific PCA intercept cancels when subtracting the reference. We restrict the analysis to combinations with at least three held-out profiles per cell type. For target cell type *c*, let C*_−c_* denote the five remaining cell types. We define reference profiles and mappings as

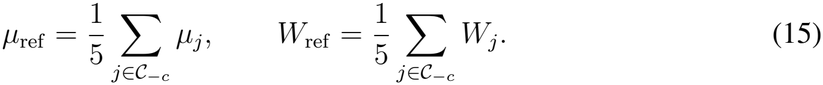

Subtracting the reference eliminates the common molecular baseline *b*. We estimate *h* by ridge regression,

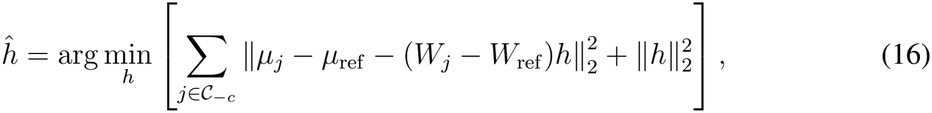

and predict the target molecular contrast as (*W_c_* − *W*_ref_)*ĥ*. The target mean profile is excluded from both reference construction and estimation of *h*, and all mappings are learned independently of the donors used to estimate the mean profiles. Reconstruction accuracy is assessed by Pearson correlation across the 300 molecular PC coordinates and pooled zero-reference *R*^2^. The analysis comprises 330 RNA and 60 ATAC mean contrast predictions.

Gene-space reconstruction can be evaluated by back-projecting each predicted contrast using the corresponding orthonormal training-fold PCA loadings. If *f*_PCA_ is the fraction of pooled squared observed gene-space contrast retained within the PCA subspace, then

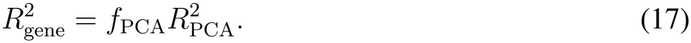

Here the denominator is the squared norm of the full observed molecular contrasts across all 20,693 retained features.

### Robustness of cell-type mean reconstruction

We evaluate whether reconstruction depends on the relative alignment of the mappings, their association with cell type and the donor correspondence from which they are learned. All controls use the same held-out mean contrasts and ridge penalty as the primary analysis. First, we independently right-multiply each mapping by a random orthogonal matrix generated by QR decomposition of a Gaussian matrix, with signs adjusted to sample uniformly from the orthogonal group. This preserves *W_c_W_c_*^T^ while disrupting the relative alignment of the mappings. Rotations are sampled independently by cell type, modality and fold. Across 99 realizations, the median of the replicate median Pearson correlations decreases from 0.959 to 0.131 for RNA and from 0.938 to 0.083 for ATAC. Applying a common orthogonal transformation to all mappings within each fold and modality leaves reconstruction unchanged to numerical precision.

Second, we evaluate all 6! = 720 assignments of mappings to cell types within each modality, applying each assignment consistently across folds. The correct assignment ranks first in both modalities by median Pearson correlation and pooled zero-reference *R*^2^.

Finally, we refit the joint shared-state model after independently permuting training profiles within each cell type, modality, cohort and brain region. This preserves within-group molecular distributions, regional mean differences and missing-view structure while disrupting correspondence across views. The training-fold chemistry calibration, centering and PCA are held fixed. Models are refitted with five ALS iterations and otherwise unchanged parameters, including the same initialization rule and seed. Matched five-iteration refits yield median reconstruction correlations of 0.958 for RNA and 0.937 for ATAC, closely reproducing the primary 100-iteration model. Across nine shuffled realizations, the median of the replicate median correlations decreases to 0.352 and 0.051, respectively; pooled *R*^2^ is negative for every shuffled realization in both modalities. Randomization uses seed 20261215 with fold- and replicate-specific random streams.

### Prediction of chronological age

For each molecular view in Catching donors younger than 89 years, age is predicted by ridge regression using the saved outer-training molecular coordinates. The penalty is selected from 33 logarithmically spaced values between 10*^−^*^3^ and 10^5^ using five inner folds and mean squared prediction error. The selected regression is fitted to the outer training donors and applied to held-out donors. Inner tuning is conditional on the saved outer-training PCA representation. View predictions are also averaged over the available views of each donor to form a consensus. Performance is assessed using Pearson and Spearman correlation, mean-centered *R*^2^, and mean absolute error.

Age information in the shared state is evaluated separately by ridge regression on the full-model common-gauge *Z*, using the saved five donor folds, five-fold inner tuning, and the same penalty grid. Only the age readout is cross-validated in this analysis: the full unsupervised molecular representation has used all eligible donors. We therefore interpret this result as an age readout conditional on the fitted shared state, separately from the molecularly held-out view-based predictions.

### Age-associated molecular trajectories

Within each view, multivariate ordinary least squares estimates the slope of molecular coordinates with centered chronological age. Reproducibility is assessed using 50 random donor split halves, fitting slopes independently in each half and comparing their cosine similarity. The saved full-data PCA basis is shared by both halves. A covariance-aware Wald diagnostic compares slope differences within the supported eigenspace of their summed covariance, retaining eigenvalues above 10*^−^*^8^ times the largest eigenvalue; a diagonal-covariance diagnostic is also calculated. Split summaries describe sensitivity to donor sampling within the fitted representation.

The shared aging direction *γ_Z_* is estimated by regressing full-model common-gauge states on centered age. Its molecular manifestation in view *v* is *W* (*v*)*γ_Z_*, which is compared with the directly estimated view slope *γ_Y_* (*v*) using cosine similarity, norm ratio, and relative residual norm. Numerical comparisons use all 300 molecular components. These are cross-sectional age associations and full-fit trajectory reconstructions, not within-person aging trajectories or held-out molecular predictions.

### Recovery of published aging programs from other cell classes

We use the published SNAP-a and SNAP-n gene weights to score astrocytic and excitatory-neuronal aging programs. For each program, the 1,000 genes with largest absolute published loading are selected before intersection with the model gene universe. Retained signed weights are normalized to unit Euclidean norm. Observed scores are calculated from the original normalized mean RNA profiles in Astro and ExN.

For each saved outer donor fold, the shared state of a held-out Catching donor is inferred using the corresponding training-fitted mappings, excluding all Astro and ExN views in both RNA and ATAC. Both observed target RNA profiles and at least four remaining source views are required. Astro and ExN RNA profiles are decoded from this inferred state and back-projected to gene space using training-derived PCA loadings and centering terms. The same fixed external weights are applied to observed and predicted profiles. Observed–predicted agreement is summarized using correlation; for age-adjusted comparisons, linear age regressions are fitted separately to the scores and the residuals are correlated. The published programs are not selected or refitted using recovery performance.

### Individuality and regional molecular variation

For Figure 4A, donor retrieval uses the 529 molecular states inferred from all available views of held-out donors with the corresponding training-fold mappings and molecular representation. Fold-native states are orthogonally aligned to the common fixed gene-space anchor before pooling. For each query state *Z*(*d, r*), the candidate state for every donor *d^′^* is the arithmetic mean of their states from all available regions other than *r*. The query is assigned to the candidate with highest cosine similarity. All 84 donors are eligible candidates for each query; chance accuracy is 1*/*84. No regional means are subtracted. As a sensitivity analysis, retrieval is repeated using all-view states from the full fitted molecular model with the identical query population and galleries.

To assess anatomical signatures, states of training and held-out donors in each fold are inferred using that fold’s fixed molecular representation and mappings. Mean regional states are calculated separately in the training and held-out groups, then centered across the ten regional means within each group. Each held-out regional signature is matched to the training signature with highest cosine similarity in the same fold-native latent coordinates.

To partition reproducible molecular variation, we restrict to the 32 donors with measurements from all ten regions. The balanced design admits the orthogonal decomposition

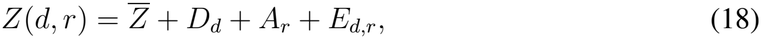

where *D_d_* and *A_r_* are the marginal donor and regional means relative to the grand mean, and *E_d,r_* is the residual. Component energies are sums of squared latent coordinates across all 320 observations. We estimate finite-nucleus measurement noise using the five physical-nucleus split pairs described above. For each view of each held-out observation, the PCA-space noise vector in a split is

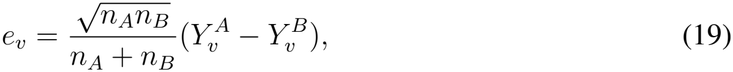

where each half has been adjusted using its own assay fractions. Noise is propagated through the fixed linear state estimator using the same observed views as the full observation and rotated into the common gauge. We apply the identical balanced decomposition to each propagated noise realization. For each component, the mean noise energy across splits is subtracted from the observed energy; the reproducible variance fraction is the resulting component energy divided by the total noise-corrected energy.

### Donor-level molecular variation and dementia

For Figure 4B, donor-level molecular states *Z̅_d_* are arithmetic means of all available regional states from the full fitted representation, without regional adjustment or weighting. PCA of the 84 donor averages identifies the dominant directions of interindividual latent-state variation. The leading molecular principal component is obtained without clinical or pathological information; its arbitrary sign is oriented toward increasing global CPS for descriptive display only. Associations with dementia are assessed in 42 donors with and 42 donors without dementia using three L2-regularized logistic regression models: molecular PC1 alone, neuropathological and demographic predictors alone, and their combination.

The neuropathology model includes global CPS, global amyloid CPS and global phosphorylated-tau CPS, together with their squared standardized values; Braak, Thal, CERAD and AD neuropathologic change categories; and age, sex, APOE genotype and postmortem interval. Continuous predictors are median-imputed where missing and standardized using training statistics.

The three quadratic terms are appended after initial standardization, and the resulting continuous design is standardized again. Categorical predictors are one-hot encoded, treating missing values as a separate category and ignoring unseen categories at evaluation.

We use ten repeats of five-fold stratified donor cross-validation (seeds 123–132), with four stratified inner folds to select the inverse regularization strength from 13 logarithmically spaced values between 10*^−^*^2^ and 10^4^ by mean inner-validation log loss. Molecular PC1, its standardization and all neuropathology predictor transformations are refitted within the relevant training partition, including inner folds. The ten held-out probabilities for each donor are averaged before evaluating ROC AUC. Comparative AUC intervals are obtained from 5,000 paired donor-bootstrap resamples of the resulting probabilities, stratified by dementia status. The dementia readout is held out conditional on the full unsupervised molecular representation; the underlying molecular model is not refitted for these clinical folds.

### Pathology-associated molecular variation

For Figure 4C, we use the same 84 full-fit donor-average molecular states. We estimate the molecular direction associated with global CPS by multivariate ordinary least squares,

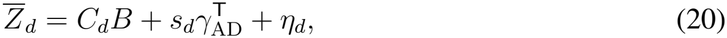

where *s_d_* is global CPS and *C_d_* contains an intercept, age, sex and postmortem interval. Age, sex and postmortem interval are centered using training-donor means, with age and postmortem interval divided by ten. The unit pathology-associated direction is *u* = *γ*_AD_*/* ∥ *γ*_AD_ ∥_2_.

In ten repeated five-fold donor cross-validations (seeds 123–132), we fit both the covariate coefficients and the pathology direction in training donors and score each held-out donor as

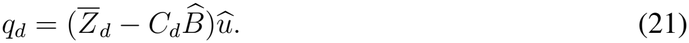

The ten scores for each donor are averaged. The association of these held-out scores with measured CPS is summarized by Pearson correlation. The procedure is repeated after excluding the 11 donors annotated as severely affected by SEA-AD. For visualization, the all-donor scores are summarized in five approximately equal-count CPS bins using medians, with bootstrap standard errors from 2,000 donor resamples per bin. Robust LOWESS smoothing uses fraction 0.5 and three robustness iterations. To characterize nonlinearity, separate ordinary least-squares slopes are calculated below or at, and above, CPS 0.6, and their difference is assessed using 2,000 stratified donor bootstrap resamples of the fixed held-out scores. The regression defining the direction is linear; nonlinearity is assessed in the subsequent relationship between projection and pathology. The readout is donor-held-out conditional on the full unsupervised representation. A full-cohort coefficient is retained separately for transcriptional decoding.

### Recovery of published AD-associated transcriptional effects

Figure 4D compares molecularly reconstructed transcriptional associations with published SEA-AD NEBULA differential-expression effects [18]. First, the full-cohort pathology coefficient from Figure 4C is mapped to gene space in each cell type:

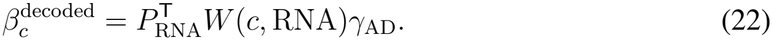

Second, using the five canonical molecular folds, we infer states for held-out donor–region observations while excluding both RNA and ATAC of the target cell type, requiring at least three remaining views. We decode the target RNA coordinates with its training-fitted mapping and RNA PCA loadings. A third, cross-fitted all-view comparison uses the same procedure without target exclusion. The pathology-associated gene coefficients are obtained by regressing the arithmetic mean of each donor’s regional predicted gene-space deviations on global CPS and the same covariates as in Figure 4C. Equivalently, the CPS row of the pseudoinverse of the donor-level regression design supplies donor weights, divided equally across a donor’s regions; weighted fold-native predictions are decoded using their corresponding fold-specific PCA loadings and summed. No pathology scores or target-class measurements enter target-excluded molecular state inference.

Published NEBULA supertypes are assigned to the six broad cell classes using the SEA-AD taxonomy independently of recovery performance. We average valid published coefficients equally across supertypes within each broad class. Nonfinite coefficients or *p* values and entries with coefficient zero and *p* = 1 are omitted, using the latter combination as an apparent placeholder in the supplied export. For a cell class containing *m* supertypes, gene coverage is defined as the ⌈*m/*2⌉-th largest valid positive expression fraction across its supertypes. Genes require finite aggregate effects and positive coverage. Among 16,192 shared genes, we rank eligible genes within each reference cell class by decreasing coverage, breaking ties by gene symbol.

This ranking does not use either published or predicted effect magnitude or significance.

For each reference class, we retain its top *N* genes and calculate Spearman correlations of the published effects with each modeled cell class using the identical target-specific gene set. We vary *N* over 50, 100, 250, 500, 1,000, 2,000, 3,000, 5,000, 7,500, 10,000, 14,000 and 14,617 (the smallest number of eligible genes across cell classes). The matched statistic is the mean of the six diagonal correlations; the unmatched statistic is the mean of the 30 off-diagonal correlations for full-state decoding. The target-excluded comparison uses the corresponding matched correlations. Published effects are an independently computed reference from SEA-AD rather than an independent donor cohort; the full-range NEBULA reference excludes severely affected donors, whereas the primary molecular direction includes them.

### Bidirectional prediction of molecular state and cellular composition

Figure 4E uses the balanced subset of 32 donors with observations in all ten regions. Original counts for 207 neuronal and non-neuronal supertypes are matched to donor–region observations. For each supertype, let *n_t_* be its count and *N* the total count of its full neuronal or non-neuronal compartment before feature selection. The composition coordinate is

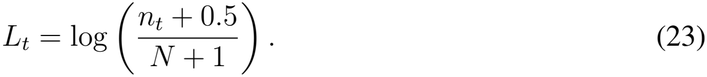

We retain supertypes with a median count of at least 20 in at least one region, yielding 151 composition features.

For each direction (*Z* to composition and composition to *Z*), we fit a multivariate ridge regression on the training donors of each canonical molecular fold. Training and held-out molecular states are inferred in the same fold-native coordinates from the corresponding training-fitted representation. Predictors are centered and scaled by a single root-mean-square training scale across all coordinates, preserving relative coordinate variances; outcomes are centered and an intercept is retained. The ridge penalty is selected from 17 logarithmically spaced values between 10*^−^*^2^ and 10^6^ by minimizing pooled squared prediction error in four inner donor-grouped folds. Predicted molecular states are rotated into the common gauge before pooling.

We fit both prediction directions to complete, unadjusted states and composition profiles. After pooling the held-out predictions, observed and predicted arrays are separately decomposed into grand mean, donor, anatomical and local components using the balanced design defined for Figure 4A. For each centered component *V* we report the pooled coefficient of determination

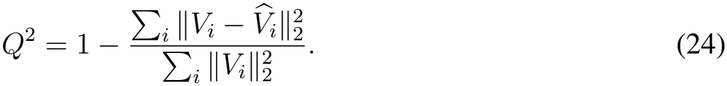

This evaluates recovery of the component in molecularly and regression-held-out donors rather than a separate regression on residualized observations.

To test whether abundance information is present in other cell types, we repeat composition prediction for the 147 retained supertypes assigned to the six modeled broad classes, fitting a separate multivariate ridge readout for each parent class. We compare full-state predictions with predictions from states inferred without RNA or ATAC measurements of the corresponding broad class, in both training and held-out observations. We use identical folds, target features and inner penalty selection. To quantify correspondence independently of systematic regional differences, we subtract each region’s observed and predicted mean composition separately and calculate the Pearson correlation across donor–region observations for each supertype. We summarize these within-region correlations by their median across the 147 supertypes.

### Evaluation metrics and statistical summaries

Profile-level prediction correlation is Pearson correlation across the 300 molecular coordinates of one observed and predicted target. Cosine similarity compares vector directions without subtracting their coordinate means. For centered molecular profiles, the zero-reference pooled coefficient of determination is

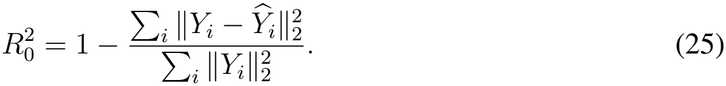

This differs from mean-centered *R*^2^ for scalar age prediction and from the component-specific *Q*^2^ used for molecular–composition prediction. Norm ratios and relative residual norms additionally assess amplitude and reconstruction error.

Where donor bootstrap intervals are reported, biological donors are resampled with all associated regional and cellular observations retained together, using paired draws for model comparisons. Cross-validation folds overlap in their training donors and are not independent replications. Interquartile ranges across contexts, regions, or repeated splits summarize the displayed variation and are distinguished from donor-bootstrap confidence intervals. Expression-coverage ranking for the published transcriptional reference does not constitute a new gene-level significance test. Associations with age and pathology are cross-sectional and do not establish temporal progression or causal regulation.

## Data Availability

All data used in this study are publicly available. The single-nucleus RNA and chromatin accessibility data from healthy brain donors are described in Catching et al. [17]. The multiregional molecular profiles, neuropathological measurements, cellular composition data and differential-expression results from the Seattle Alzheimer’s Disease Brain Cell Atlas (SEA-AD) are described in [16, 18]. The gene weights defining the SNAP-a and SNAP-n transcriptional programs are available from Ling et al. [21].

## Declaration of generative AI use

During the preparation of this work the author used ChatGPT (OpenAI) in order to generate code and edit manuscript for clarity. After using this tool, the author reviewed and edited the content as needed and takes full responsibility for the content of the published article.

## Acknowledgments

We thank Miah Wander for useful suggestions that improved the clarity of the manuscript.

## Footnotes

1 Chromatin accessibility measurements in SEA-AD are restricted to the MTG.

2 Ages are capped at 89 in the released data to protect donor privacy.

## References

1. Kitano H. Systems biology: a brief overview. science 2002; 295:1662–4

2. Regev A, Teichmann SA, Lander ES, Amit I, Benoist C, Birney E, et al. The human cell atlas. elife 2017; 6:e27041

3. Consortium* TTS, Jones RC, Karkanias J, Krasnow MA, Pisco AO, Quake SR, et al. The Tabula Sapiens: A multiple-organ, single-cell transcriptomic atlas of humans. Science 2022; 376:eabl4896

4. Rao A, Barkley D, França GS, and Yanai I. Exploring tissue architecture using spatial transcriptomics. Nature 2021; 596:211–20

5. Gulati GS, D’Silva JP, Liu Y, Wang L, and Newman AM. Profiling cell identity and tissue architecture with single-cell and spatial transcriptomics. Nature reviews Molecular cell biology 2025; 26:11–31

6. Browaeys R, Saelens W, and Saeys Y. NicheNet: modeling intercellular communication by linking ligands to target genes. Nature methods 2020; 17:159–62

7. Mitchel J, Gordon MG, Perez RK, Biederstedt E, Bueno R, Ye CJ, et al. Coordinated, multicellular patterns of transcriptional variation that stratify patient cohorts are revealed by tensor decomposition. Nature biotechnology 2025; 43:1192–201

8. Zahid HJ. The Separable Organization of Immune Transcriptional Responses. bioRxiv 2026 :2026–9

9. Siletti K, Hodge R, Mossi Albiach A, Lee KW, Ding SL, Hu L, et al. Transcriptomic diversity of cell types across the adult human brain. Science 2023; 382:eadd7046

10. Lu T, Pan Y, Kao SY, Li C, Kohane I, Chan J, et al. Gene regulation and DNA damage in the ageing human brain. Nature 2004; 429:883–91

11. Mathys H, Davila-Velderrain J, Peng Z, Gao F, Mohammadi S, Young JZ, et al. Single-cell transcriptomic analysis of Alzheimer’s disease. Nature 2019; 570:332–7

12. Mathys H, Boix CA, Akay LA, Xia Z, Davila-Velderrain J, Ng AP, et al. Single-cell multiregion dissection of Alzheimer’s disease. Nature 2024; 632:858–68

13. Green GS, Fujita M, Yang HS, Taga M, Cain A, McCabe C, et al. Cellular communities reveal trajectories of brain ageing and Alzheimer’s disease. Nature 2024; 633:634–45

14. Jeffries AM, Yu T, Ziegenfuss JS, Tolles AK, Baer CE, Sotelo CB, et al. Single-cell transcriptomic and genomic changes in the ageing human brain. Nature 2025; 646:657–66

15. Morabito S, Miyoshi E, Michael N, Shahin S, Martini AC, Head E, et al. Single-nucleus chromatin accessibility and transcriptomic characterization of Alzheimer’s disease. Nature genetics 2021; 53:1143–55

16. Gabitto MI, Travaglini KJ, Rachleff VM, Kaplan ES, Long B, Ariza J, et al. Integrated multimodal cell atlas of Alzheimer’s disease. Nature neuroscience 2024; 27:2366–83

17. Catching A, Weller CA, Hu F, Bromberek S, Abbas S, Daida K, et al. Single-nucleus multiome analysis in the human prefrontal cortex identifies gene expression and cis-regulatory elements associated with aging. Cell reports 2026; 45

18. Travaglini KJ, Gabitto MI, Ding Y, Agrawal A, Postupna N, Mahoney JT, et al. Multiregional single-cell profiling reveals shared and specialized cellular vulnerability in Alzheimer’s disease. bioRxiv 2026 :2026–7

19. Argelaguet R, Arnol D, Bredikhin D, Deloro Y, Velten B, Marioni JC, et al. MOFA+: a statistical framework for comprehensive integration of multi-modal single-cell data. Genome biology 2020; 21:111

20. McCarthy DJ, Chen Y, and Smyth GK. Differential expression analysis of multifactor RNA-Seq experiments with respect to biological variation. Nucleic acids research 2012; 40:4288–97

21. Ling E, Nemesh J, Goldman M, Kamitaki N, Reed N, Handsaker RE, et al. A concerted neuron–astrocyte program declines in ageing and schizophrenia. Nature 2024; 627:604– 11

22. Panwar B, Schmiedel BJ, Liang S, White B, Rodriguez E, Kalunian K, et al. Multi– cell type gene coexpression network analysis reveals coordinated interferon response and cross–cell type correlations in systemic lupus erythematosus. Genome Research 2021; 31:659–76

23. Jerby-Arnon L and Regev A. DIALOGUE maps multicellular programs in tissue from single-cell or spatial transcriptomics data. Nature biotechnology 2022; 40:1467–77

24. Cain A, Taga M, McCabe C, Green GS, Hekselman I, White CC, et al. Multicellular communities are perturbed in the aging human brain and Alzheimer’s disease. Nature neuroscience 2023; 26:1267–80

25. Michod RE. Evolution of individuality during the transition from unicellular to multicellular life. Proceedings of the National Academy of Sciences 2007; 104:8613–8

26. West SA, Fisher RM, Gardner A, and Kiers ET. Major evolutionary transitions in individuality. Proceedings of the National Academy of Sciences 2015; 112:10112–9

27. Noble D. A theory of biological relativity: no privileged level of causation. Interface focus 2012; 2:55–64

28. Heinz S, Benner C, Spann N, Bertolino E, Lin YC, Laslo P, et al. Simple combinations of lineage-determining transcription factors prime cis-regulatory elements required for macrophage and B cell identities. Molecular cell 2010; 38:576–89

29. Arendt D, Musser JM, Baker CV, Bergman A, Cepko C, Erwin DH, et al. The origin and evolution of cell types. Nature Reviews Genetics 2016; 17:744–57

30. Alasoo K, Rodrigues J, Mukhopadhyay S, Knights AJ, Mann AL, Kundu K, et al. Shared genetic effects on chromatin and gene expression indicate a role for enhancer priming in immune response. Nature genetics 2018; 50:424–31

31. Fixsen BR, Han CZ, Zhou Y, Spann NJ, Saisan P, Shen Z, et al. SALL1 enforces microglia-specific DNA binding and function of SMADs to establish microglia identity. Nature immunology 2023; 24:1188–99

32. Calderon D, Nguyen ML, Mezger A, Kathiria A, Müller F, Nguyen V, et al. Landscape of stimulation-responsive chromatin across diverse human immune cells. Nature genetics 2019; 51:1494–505

